# Paired genome-wide CRISPRi and CRISPRa screens in human keratinocytes expressing HPV16 E6/E7

**DOI:** 10.64898/2026.12.11.773250

**Authors:** Danny Papini, Leah B Soriaga, Chukwudumebi Okonkwo, Kyoungwha Pang, Jayoung Choi, Kathryn E Woods, Zeyu Zhu, Suji Kim, Alina Xiaoyu Yang, Karl Munger, Elizabeth A White, Amalio Telenti, Seungmin Hwang

**Author notes:** Corresponding author: Seungmin “Sam” Hwang, Broad Institute of MIT and Harvard, 415 Main Street, Cambridge, MA, 02142.

## Abstract

High-risk human papillomavirus infection causes approximately 5% of human cancers, and no mechanism-based therapy exists to treat HPV-associated precancerous lesions or cancers. High-risk HPV E6 and E7 oncoproteins are necessary and sufficient to immortalize human keratinocytes, but the host genes that enable or inhibit the carcinogenic activity of high-risk E6 and E7 have not been surveyed at genome scale in a normal genetic background. Here we report paired genome-wide CRISPR interference and activation screens performed in human foreskin keratinocytes expressing HPV16 E6 and E7, assayed for survival in growth assays of over 40 days and for survival after induction of anoikis. The screens identified several hundred genes influencing survival, most of which are essential in many cell types. Filtering out these essential genes resulted in 239 non-common essential candidates, including genes in lipid and sterol biosynthesis and mitochondrial function, and 26 of these were retested individually in growth assays combined with confirmation of target transcript inhibition or activation. The anoikis-resistance screens identified a small set of genes that restrain survival after detachment, including genes involved in IKK/NF-κB signaling, the Hippo pathway, adhesion and cytoskeletal regulation, and keratinocyte differentiation. Network integration of both screens separated generic survival machinery, meaning clusters dominated by common-essential genes, from non-common-essential modules for lipid and sterol biosynthesis, mitochondrial function, Hippo and Rho/actin signaling, and NF-κB signaling, which are candidates for E6/E7-specific dependencies. Defining which of these dependencies are unique to cells that express HPV oncoproteins will help guide host-directed therapeutic strategies against HPV-driven oncogenesis.

## Introduction

Human Papillomaviruses (HPVs) are a large family of double-stranded DNA viruses. Over 400 HPV genotypes have been sequenced, some of which are mucosotropic viruses classified as either high or low risk based on their oncogenic potential^1^. High-risk HPVs cause about 5% of cancers worldwide, including nearly all cases of cervical cancer^2^. Despite the success of prophylactic vaccines in preventing new infections^3, 4^, no mechanism-based therapies exist to treat established HPV-associated precancerous lesions or cancers^5^. Developing host-directed therapeutic strategies requires a deeper understanding of the cellular pathways that support HPV-driven oncogenesis^6, 7^.

HPV16 causes the majority of HPV-associated cancer cases, and the host cell targets and carcinogenic activities of the HPV16 oncoproteins have been studied extensively^7, 8^. The high-risk HPV oncoproteins E6 and E7 are necessary and sufficient to immortalize human keratinocytes, and immortalization is an essential precursor to cancer development and progression^9^. High-risk HPV E6 and E7 immortalize keratinocytes by binding and targeting for degradation host cell tumor suppressors, including RB1, p53, and PTPN14^10^. Inactivation of these host proteins has consequences including increased proliferation, impaired epithelial differentiation, and an increased capacity to survive detachment-induced apoptosis, anoikis.^6^.

Functional genomics offers a systematic way to map host-pathogen interactions, yet genomic studies of HPV-associated disease have mostly profiled established tumors^11–13^, and genome-wide functional screens have largely relied on cancer cell lines^14–16^. Because cancer cell lines carry extensive somatic alterations and aneuploidy alongside E6/E7 expression, it is difficult to determine which vulnerabilities depend directly on the viral oncoproteins^17–19^. To our knowledge, genome-wide clustered regularly interspaced short palindromic repeats (CRISPR)^20^ screens have not been reported in human keratinocytes expressing HPV16 E6 and E7.

Here, we report paired genome-wide CRISPR interference (CRISPRi) and CRISPR activation (CRISPRa) screens in human foreskin keratinocytes (HFKs) from two donors expressing HPV16 E6 and E7. By comparing loss- and gain-of-function perturbations in the keratinocytes, we aimed to capture early events in HPV-driven transformation, before other oncogenic alterations accumulate. We assessed two phenotypes associated with transformation: cell survival over a 40-day time course and survival after detachment from a substrate. The screens identified several hundred candidate genes. Excluding DepMap common-essential genes yielded a set of 241 hits (239 unique genes), including genes in lipid and sterol biosynthesis and mitochondrial function, and we confirmed 26 of these individually in both donor lines with transcript-level validation. In contrast, the anoikis-resistance screens identified 13 genes, 10 of which map to four biological processes: IKK/NF-κB signaling, the Hippo pathway (recovered reciprocally via *NF2* [merlin] loss and *WWTR1* [TAZ] activation), cell adhesion and cytoskeletal regulation, and keratinocyte differentiation. Several of these pathways have known roles in E6/E7 biology^21–23^. Network integration of both screens separated generic survival machinery, meaning clusters dominated by common-essential genes, from non-common-essential modules for lipid and sterol biosynthesis, mitochondrial function, Hippo and Rho/actin signaling, and NF-κB signaling, which are candidates for E6/E7-specific dependencies. Counter-screens in HPV-negative keratinocytes and HPV-positive carcinoma cells are needed to determine which host gene dependencies and restraints are specific to cells that express HPV16 oncogenes.

## Results

### Establishing genome-wide CRISPRi and CRISPRa screens in HPV16 E6/E7-expressing keratinocytes

The survival of human epithelial cells in months-long culture experiments requires several alterations to cell signaling pathways^24, 25^. Such alterations could include genetic changes that promote proliferation, inhibit differentiation or apoptosis, or cause a variety of other adaptations that enable the maintenance of cells in culture^26, 27^. Relatively few alterations are required to maintain cells in culture, yet those changes that enable the survival of cultured human cells faithfully recapitulate the genetic alterations that commonly drive human cancer^27, 28^. For example, mutations in cellular growth control pathways such as the retinoblastoma/cell cycle pathway and the p53 signaling pathway enable the survival of cultured cells and are frequent drivers of human cancer^24, 25^. Systematic identification of genes required for the long-term survival of cultured human keratinocytes therefore has high potential to reveal the genes that are mutated to enable carcinogenesis in the same cell type.

To systematically identify host genes that support or restrict the survival of human epithelial cells expressing the HPV16 E6 and E7 oncogenes, we established a functional genomics pipeline in human foreskin keratinocytes (HFKs). HFKs from two donors (HFK-5137 and HFK-5139) were transduced with pLXSN-16E6E7 to express HPV16 E6 and E7 (hereafter HFK-E6/E7) and with a lentivirus that expresses either dCas9-KRAB (for CRISPRi), dCas9-VP64 (for CRISPRa), or active Cas9 (for CRISPR knock-out, CRISPRko)^20^. To compare CRISPRko with CRISPRi, we transduced Cas9-expressing and dCas9-KRAB-expressing HFK-E6/E7 cells with a genome-wide CRISPRko sgRNA library and selected with puromycin (Figure S1A). In Cas9-expressing cells, only about 10% of cells remained viable after selection, which may reflect toxicity from Cas9 cleavage, loss of genes targeted by the library, or both. In dCas9-KRAB cells, the same library caused no significant toxicity, as expected, because CRISPRko sgRNAs target coding sequences, whereas dCas9-KRAB represses transcription only when guided to a promoter; library delivery and sgRNA expression are therefore not themselves toxic. Because Cas9-expressing cells showed marked loss of viability, we used CRISPRi rather than CRISPRko for the genome-wide loss-of-function screens and paired them with complementary CRISPRa screens. To sustain continuous proliferation upon regular passaging over extended culture, we maintained cells at a seeding density of 1 x 10^6^ cells per 15-cm dish across passages (Figure S1B).

Cell survival screens were performed by transducing HFK-E6/E7-dCas9-KRAB with the genome-wide Dolcetto Set A (CRISPRi) library and by transducing HFK-E6/E7-dCas9-VP64 with the Calabrese Set A (CRISPRa) library^29^ at a low multiplicity of infection (MOI) to favor single-sgRNA integration. Transduction was performed on Day 19 post-thaw and followed by puromycin selection on Day 21 post-thaw (Figure 1A). Selected populations experienced a transient viability bottleneck between Days 24 and 27 (5–8 days post-transduction), as expected because the CRISPRi library, unlike the CRISPRko library tested in Figure S1A, represses essential genes. We therefore scaled starting populations for transduction to 60–132 million cells to buffer cell loss and maintain high library coverage (30–40 million cells per passage) (Table S1). Populations were passaged every three days for 39 days after the puromycin selection was complete. Genomic DNA (gDNA) was harvested from cells collected at each passage, and sgRNA cassettes were amplified and analyzed by next-generation sequencing (NGS) to track sgRNA enrichment and depletion over time.

**Figure 1.**
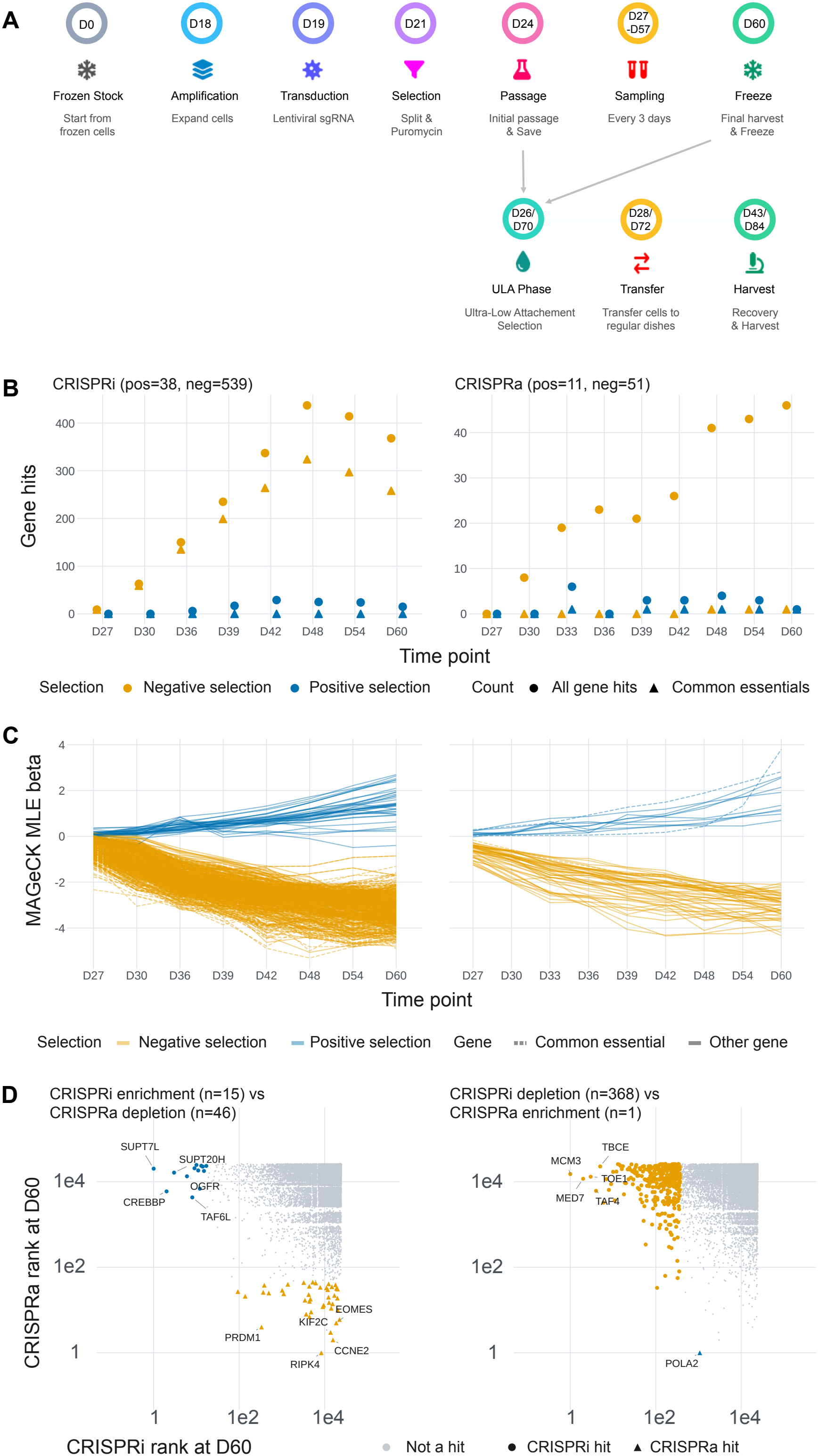
Paired genome-wide CRISPRi and CRISPRa screens identify genes that support or restrict survival of HFK-E6/E7. (A) Screen workflow. The top flow shows the survival screens; the bottom flow is the added anoikis-resistance arm. (B-D) Survival screens in HFK-5137 and HFK-5139 expressing HPV16 E6/E7, scored against the D24 baseline with MAGeCK MLE (CRISPRi left, CRISPRa right). A gene is a hit at a time point if its permutation FDR is <0.05; the sign of beta gives the direction. (B) Hits per time point by direction (negative selection, depleted; positive selection, enriched). Triangles mark DepMap 24Q4 common-essential genes. Totals across time points are in the panel titles (CRISPRi 539 depleted, 38 enriched; CRISPRa 51 depleted, 11 enriched). (C) MAGeCK MLE beta over time for every gene that is a hit at any time point. Common-essential genes are dashed. (D) Each gene’s D60 rank in one screen against its rank in the opposite modality for the same phenotype. Left, CRISPRi enrichment against CRISPRa depletion (n = 15 and 46 hits). Right, CRISPRi depletion against CRISPRa enrichment (n = 368 and 1 hits). Circles, CRISPRi hits; triangles, CRISPRa hits; colors show selection direction. The plot covers the 17,335 genes scored by both libraries (control features excluded). A further 914 genes were scored only by CRISPRi and 2,165 only by CRISPRa.

### Time-course survival screens identify distinct sets of growth-supporting and growth-restricting host genes

We scored gene-level growth effects across the time course using MAGeCK MLE^30^, modeling each time point against the Day 24 baseline while controlling for donor variability. Guide-level quality control confirmed that samples ordered by donor and time point in principal component analysis (PCA), with progressive selection reflected by increasing Lorenz curve curvatures and Gini coefficients (Figures S1C-D). Median sequencing depth exceeded 374 reads per guide in all samples of CRISPRi screens and 625 reads per guide in CRISPRa screens (Table S2). Across all time points, CRISPRi and CRISPRa screens returned hundreds of significant hits, i.e. those with FDR [false discovery rate] < 0.05 (Figure 1B). Guides matching common essential genes were expected to deplete in the CRISPRi screen; according to DepMap curation (DepMap 24Q4 Public; https://depmap.org/portal/)^16, 31^, these genes comprise 73% (395/539) of the union of guide-depleted CRISPRi hits across time points (68% of all 577 CRISPRi hits; Table S3).

For both CRISPRi and CRISPRa screens, MAGeCK MLE betas (gene-level effect size) for called hits at any time point started near 0 and increased steadily over the time course, corresponding to either targeting guide enrichment or depletion (Figure 1C). Because the enrichment and depletion profiles did not suggest multiple distinct temporal patterns, we evaluated the union of hits for follow-up and annotated each gene as common essential or not. For each screen and selection direction, genes were prioritized based on aggregate ranking across the number of time points in which they scored as a hit, best FDR, and best fit coefficient (Table S3).

Since the temporal profiles of MAGeCK MLE betas suggested a relative increase in effect sizes over time, we profiled the ranking of scored genes in complementary screen directions at the final Day 60 time point (Figure 1D). We compared which genes scored as hits for a given phenotype in one of the screens. For survival restriction, CRISPRi scored 15 genes and CRISPRa scored 46; for survival support, CRISPRi scored 368 and CRISPRa scored 1. In both cases the top-ranked hits showed limited overlap between modalities (Figure 1D). In fact, only *LATS2* and *LPAR5* scored as complementary hits in both CRISPRi and CRISPRa screens at any time point. CRISPRi reveals genes that are expressed in keratinocytes and whose loss changes growth, whereas CRISPRa reveals genes with room to increase expression and whose gain changes growth. Thus, the limited overlap between modalities is not unexpected^32, 33^. Between HFK-5137 and HFK-5139, 58.0% and 68.6% of identified hits overlapped in the CRISPRi and CRISPRa screens, respectively. This level of concordance is consistent with high-quality, reproducible genome-wide perturbation screens^34^.

### Individual genetic confirmation validates growth inhibition across hits

Excluding DepMap common-essential genes narrowed the survival screen output to 182 CRISPRi and 59 CRISPRa candidate hits (Table S3). Hits were ranked by an aggregate screen score, the mean of the percentile ranks of hit count across time points, best FDR and best beta (Table S3), and we chose hits for confirmation by this score together with statistical significance, effect size and biological relevance. 12 CRISPRi and 14 CRISPRa growth-inhibiting hits (Table S4) were chosen for individual genetic confirmation in both donor lines, using one screen-derived sgRNA per gene. Following individual lentiviral sgRNA transduction and selection, we monitored cumulative population doublings for ∼3 weeks (Figures 2A-B) and quantified target transcript modulation by RT-qPCR immediately post-selection (early, time point 1/TP1) and at the end of culture (late, time point 2/TP2) (Figures S2A-B). To rule out perturbations acting non-specifically by silencing the retroviral promoter driving HPV oncogene expression, we measured HPV16 E7 transcript levels at both time points (Figures S2C-D).

**Figure 2.**
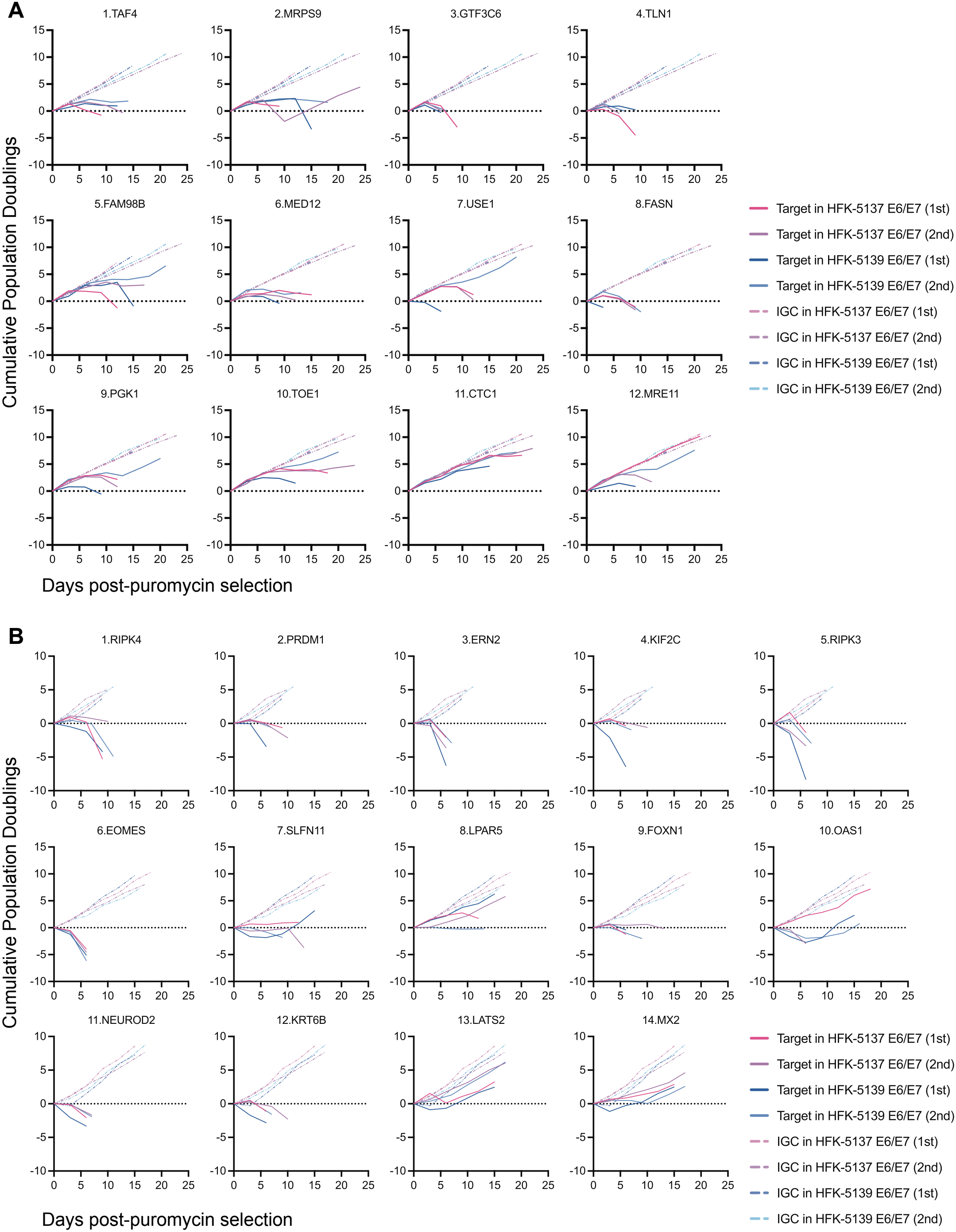
Individual confirmation of growth-inhibiting hits. Cumulative population doublings of HFK-E6/E7 cells transduced with one sgRNA per gene for (A) 12 CRISPRi hits and (B) 14 CRISPRa hits. Lines show HFK-E6/E7 from two donors, HFK-5137 and HFK-5139; n = 2 experiments each. Time zero is the first passage after puromycin selection. IGC, intergenic control. A curve ends when the culture fell to 1x10^5^ cells and was harvested. Genes are ordered by aggregate screen rank. Transcript data are in Figure S2.

All 12 CRISPRi and 14 CRISPRa perturbations lowered cumulative population doublings at the final time point relative to intergenic controls (IGCs) in every one of 104 gene-by-culture comparisons (26 genes × 2 donors × 2 replicate experiments; γ < 0; one-sided BH q < 0.05 for all 26 genes, with MRE11 and KIF2C borderline at q = 0.049; Table S5). Target transcripts moved in the expected direction for all 26 genes, i.e., reduced by CRISPRi sgRNAs and induced by CRISPRa sgRNAs, significantly at TP1 for 10 of 12 CRISPRi and 12 of 14 CRISPRa hits, and at TP2 for 9 and 11. *FOXN1* and *OAS1* did not reach significance at either time point. HPV16 E7 transcript did not change significantly except for in the *MX2*-perturbed cells at TP1. Growth suppression was graded rather than uniform: the effect sizes (growth-rate difference from IGC) correlated with aggregate screen score (Spearman ρ = 0.69, n = 12, permutation P = 0.017 for CRISPRi; ρ = 0.67, n = 14, P = 0.011 for CRISPRa), driven largely by the lowest-ranked hits (Table S5). The reduction in cell survival was strongest for *FASN*, *TLN1*, and *GTF3C6* and weakest for *TOE1*, *CTC1*, and *MRE11* among CRISPRi hits, and strongest for *ERN2*, *RIPK3*, and *EOMES* and weakest for *LPAR5*, *LATS2*, and *MX2* among CRISPRa hits. These assays establish reproducible growth effects relative to an intergenic control in HFK-E6/E7 cells. They do not establish that the dependencies are specific to cells expressing E6 and E7, and making such a determination will require counter-screens in HPV-negative cells.

### Testing the effect of metformin and rotenone on growth of HFK-E6/E7 and HPV-positive cancer cells

Ten structural subunits of mitochondrial Complex I and one assembly factor (*NDUFAF4*)^35^ were among the 144 non-common-essential CRISPRi depleted hits (7.6%). To test whether pharmacological inhibition of Complex I phenocopies this dependency preferentially in HFK-E6/E7 cells, we measured cumulative population doublings across serial 3-day passages in primary HFK-5139, HFK-5139 E6/E7 and three HPV-positive cervical cancer lines (SiHa, Ca Ski and MS751) under continuous treatment with metformin^36, 37^ or rotenone^38^.

Metformin reduced relative growth most strongly in HFK-5139 E6/E7 (relative growth defined as doublings in treated divided by doublings in vehicle-treated cells from the matched replicate: 0.36 at 2 mM, versus 0.57 in primary HFK, P = 0.049 unadjusted, and 0.66–0.85 in the cancer lines; two or three replicates; Figure 3A). Because HFK-5139 and HFK-5139 E6/E7 cells differ in baseline growth rate, we compared relative growth, normalized to each line’s own vehicle-treated cultures, rather than absolute growth. Rotenone at 2 and 6 nM did not preferentially reduce growth of HFK-5139 E6/E7 cells (Figure 3B). Because rotenone did not reproduce the greater sensitivity to metformin, and Complex I engagement was not measured, these data do not show that the effect of metformin depends on Complex I. Metformin has been reported to slow growth of HPV-positive cancer cells^39–43^. Whether the greater sensitivity of HFK-5139 E6/E7 cells reflects E6/E7 expression, rather than differences between the two lines (HFK-5139 E6/E7 also expresses dCas9-KRAB), including baseline growth rate, would need to be tested in matched cells with and without E6/E7 to separate E6/E7-specific vulnerabilities from general keratinocyte biology.

**Figure 3.**
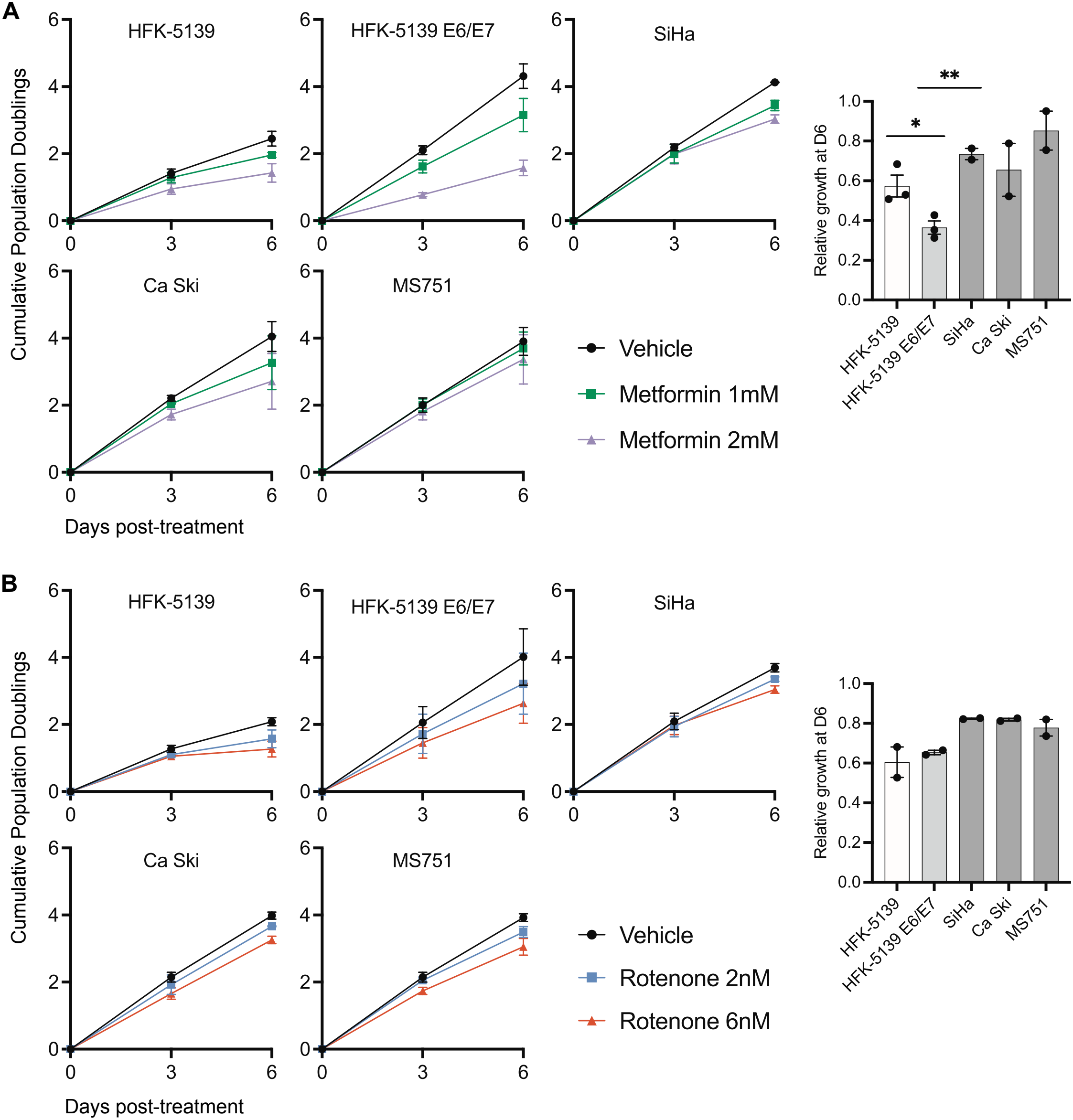
Testing the effects of metformin and rotenone on growth of HFK-E6/E7 and HPV-positive cancer cells. Parental HFK-5139 (no E6/E7), HFK-5139 expressing HPV16 E6/E7 and dCas9-KRAB (HFK-5139 E6/E7), and HPV-positive cervical cancer lines (SiHa, Ca Ski, MS751) were grown with vehicle or (A) metformin (1 or 2 mM) or (B) rotenone (2 or 6 nM). Cells were counted and replated at equal density every 3 days, and cumulative population doublings were calculated at each passage. Curves show mean ± SEM of two or three biological replicates per line. Bar graphs show relative growth (treated divided by vehicle doublings from the matched replicate) at day 6 for 2 mM metformin (A) or 6 nM rotenone (B). *, P < 0.05; **, P < 0.01 by paired t test (for HFK-5139 vs HFK-5139 E6/E7 in metformin test, all in rotenone test) or Welch’s t test (for HFK-5139 E6/E7 vs SiHa, Ca Ski and MS751 in metformin test). Only comparisons with P < 0.05 are indicated; all other comparisons were not significant. P values are unadjusted.

### Paired CRISPRi and CRISPRa screens for anoikis resistance

Building upon the keratinocyte lines established in our survival screens, we introduced an anoikis-resistance assay to identify host genes impacting anoikis-resistant survival in the HPV-driven cellular transformation. To select for anoikis-resistant cells, we cultured the HFK-E6/E7 cells expressing dCas9-KRAB, with or without the genome-wide CRISPRi sgRNA library transduction, in suspension on Ultra-Low Attachment (ULA) dishes for 16, 24, 48, or 72 hours (Figure S3A). We then evaluated the survival of the suspended cells after transferring them onto regular dishes, where the anoikis-resistant cells can adhere and recover. A 48-hour suspension on ULA dishes enriched an anoikis-resistant cell population in the CRISPRi-library transduced cells compared to the untransduced ones. This finding suggests that the genetic perturbation selected for a population of cells with increased resistance to anoikis.

We conducted CRISPRi anoikis resistance screens using two different starting cell populations (Figure 1A, Table S1). One approach was to transduce a fresh population of HFK-E6/E7 as in the survival screen; input at Day 26 (7 days post-transduction) and post-recovery output at Day 43. A second approach was to subject the Day 60 frozen populations of the survival screens to the anoikis resistance assay and screening (input at Day 70/74, output at Day 84/88). In parallel, we performed the CRISPRa anoikis resistance screen using late-passage Day 60 populations under identical 48-hour ULA selection parameters. In all approaches, surviving cells were replated onto standard adherent dishes to permit colony outgrowth before gDNA harvesting and next-generation sequencing.

### Anoikis-resistance screening results and analyses

Similar to the survival screens, PCA of guide-level counts across the CRISPRi and CRISPRa genome-wide screens organized samples primarily by donor (Figures S3B-D). Selection pressure was evident as an increase in Lorenz curve curvatures and Gini coefficients over time. Median coverage exceeded 100 reads per guide in both CRISPRi input samples but fell to 76 and 56 in the CRISPRi selection samples from frozen/recovered cells (Figures S3B-C) and to 63 in one of the two CRISPRa selection samples (the other reached 218; Figure S3D, Table S2). All remained above 50 reads per guide.

The CRISPRi anoikis-resistance screen in freshly transduced cells (Figure 4A) identified 11 significantly enriched hits, suggesting that the targeted genes restrict anoikis resistance. Seven hits shared the top statistical significance threshold (q = 7.07 x 10^-4^). Four of the seven encode components of IKK signaling^44, 45^. These are the three subunits of the IKK complex: *CHUK* (IKKα; log_2_FC = 3.63), *IKBKG* (NEMO/IKKγ; 3.25), and *IKBKB* (IKKβ; 2.26), plus *CARD10* (CARMA3; 2.79), which is the scaffold linking G-protein-coupled receptor signaling to IKK activation. The remaining three top hits were *PDCL* (3.55), *IRF6* (3.29), and *KDF1* (2.73). Four additional genes reached significance: *CTNNA1* (α-catenin; q = 0.0118, log_2_FC = 2.18), *CDCP1* (q = 0.0391), *CST11* (q = 0.0391), and *RHOA* (q = 0.0437, log_2_FC = 2.47). 93 depleted hits were identified in this arm, but 72 of them were DepMap common essentials, 67 of which were also depleted in the survival screens. It is possible that depleted hits reflect proliferation defects during post-suspension outgrowth rather than anoikis-resistance dependencies.

**Figure 4.**
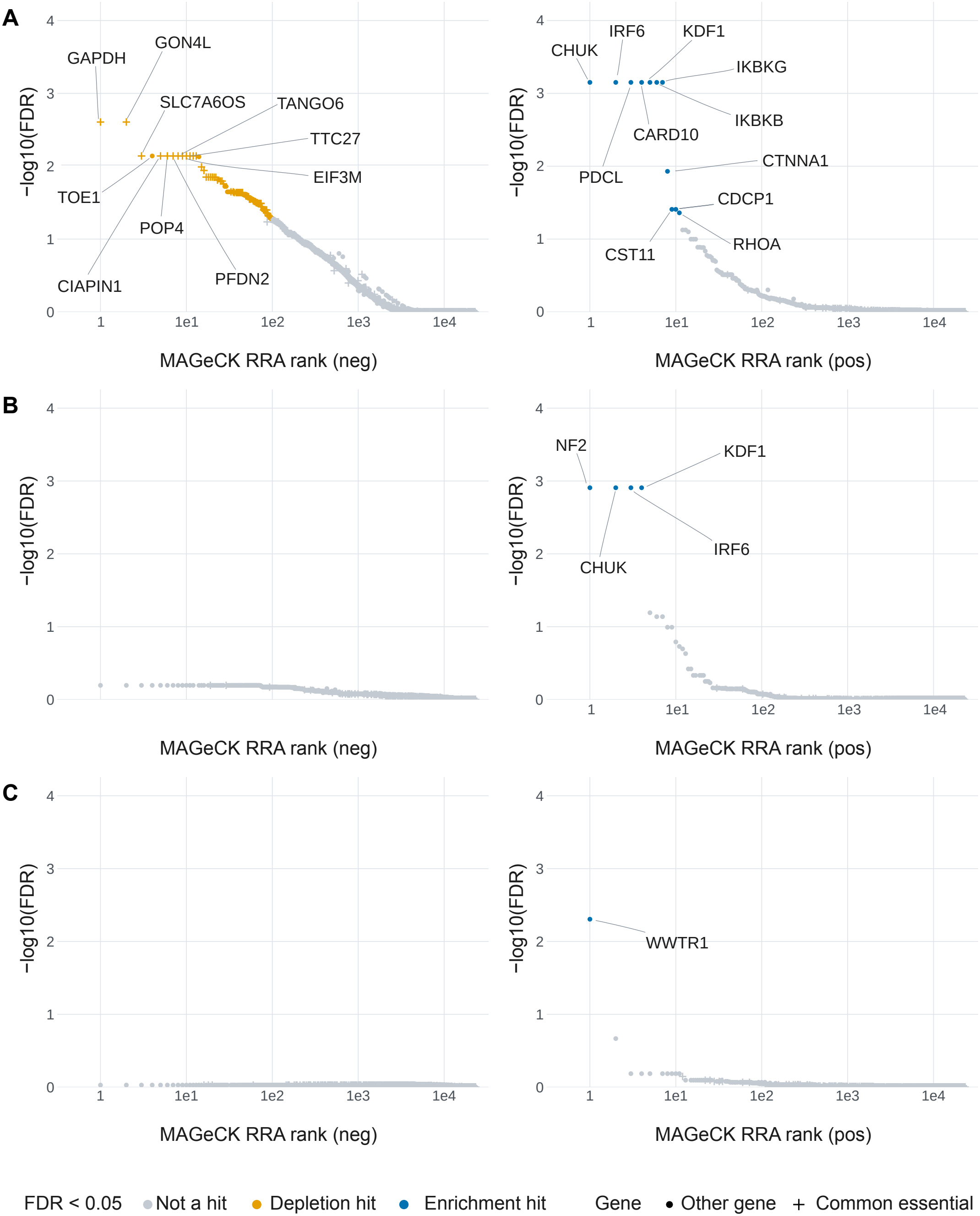
Anoikis-resistance screens. Genes were scored with MAGeCK RRA (total-count normalization; donors paired) comparing input (before selection in ULA) and selection samples (recovered after 48 hours in suspension). (A) CRISPRi, freshly transduced cells (D43 vs D26). (B) CRISPRi, frozen D60 cells (D84/88 vs D70/74). (C) CRISPRa, frozen D60 cells (D84 vs D70). In each panel the left graph shows depletion and the right shows enrichment. The x-axis is the RRA rank in that direction and the y-axis is −log10(FDR). Hits (FDR < 0.05; 106 genes in all) are colored by direction. Common-essential genes are marked with +. Top-ranked hits are labelled.

An independent screen using the frozen/recovered Day 60 populations identified four enriched genes (Figure 4B). Three of these (*CHUK*, *IRF6*, and *KDF1*) replicated the top hits from the screen of newly transduced cells (all q = 1.24 x 10^-3^). The top hit in this screen was *NF2/*Merlin (q = 1.24 x 10^-3^, log_2_FC = 3.99), which also scored in the survival screens. In contrast to the newly transduced cell screen, no depleted hits were detected. Two factors likely account for the lack of depleted hits: first, the starting Day 60 populations had already undergone substantial depletion of sgRNAs that target essential genes during prior passaging (reflected in higher baseline Gini coefficients and Lorenz curvature; Figures S3B–C), reducing confounding from proliferation defects during post-suspension outgrowth; second, lower sequencing depth in the selected samples (median 56–76 reads per guide; Table S2) limited statistical power to detect depletion. Together with the predominance of DepMap common essentials among the fresh-arm depleted hits (Figure 4A), these observations argue for interpreting the fresh-arm depletion calls with caution. To minimize proliferation-related confounding, we performed the CRISPRa anoikis-resistance screen exclusively using the late-passage Day 60 populations (Figure 4C), which yielded a single significantly enriched hit: *WWTR1*, encoding the Hippo pathway effector TAZ (q = 4.95 x 10^-3^, log_2_FC = 2.10).

Together, the three anoikis-resistance screens identified 13 enriched hits (Figures 4A-C, Table S6). Ten of the candidates can be clustered into processes that may restrict anchorage-independent survival of HFK-E6/E7: IKK/NF-κB signaling (*CHUK*, *IKBKB*, *IKBKG*, *CARD10*)^44, 45^, the Hippo pathway (*NF2* loss and *WWTR1* gain)^46^, cell adhesion and cytoskeletal regulation (*CTNNA1*, *RHOA*), and keratinocyte differentiation (*IRF6*, *KDF1*)^47, 48^. The other three candidate genes (*PDCL*, *CDCP1*, *CST11*) did not group with these modules.

### Functional network integration separates generic survival machinery from context-specific modules

To organize the functional landscape across all survival and anoikis-resistance screens, we generated gene embeddings combining protein descriptions, Gene Ontology (GO) biological process terms^49^, and physical interaction networks from STRINGdb^50^ for all hit genes across screens. Of the 674 total hit genes, including common essential genes, 646 possessed complete annotation records and were successfully profiled, ultimately resolving into 100 functional clusters based on profile similarity (Table S7).

These clusters were dominated by core cellular machinery required for basic cell survival (Figure S4). Specifically, 67 of the 100 clusters were composed of at least 50% common essential genes, encompassing fundamental processes such as spliceosome assembly, ribosome biogenesis, cytoplasmic translation, tRNA aminoacylation, DNA replication, the Mediator complex, proteasomal degradation, and kinetochore function. The predominant signatures from broadly essential genes obscures dependencies that may be specific to HFK-E6/E7 cells. To refine the candidate gene list, we filtered out these 67 common-essential-dominated clusters (comprising 468 genes) (Figure 5). Notably, the candidates related to anoikis resistance, including the IKK complex, *NF2*, *WWTR1*, *CTNNA1*, *RHOA*, *IRF6*, and *KDF1*, were not classified as common essentials.

**Figure 5.**
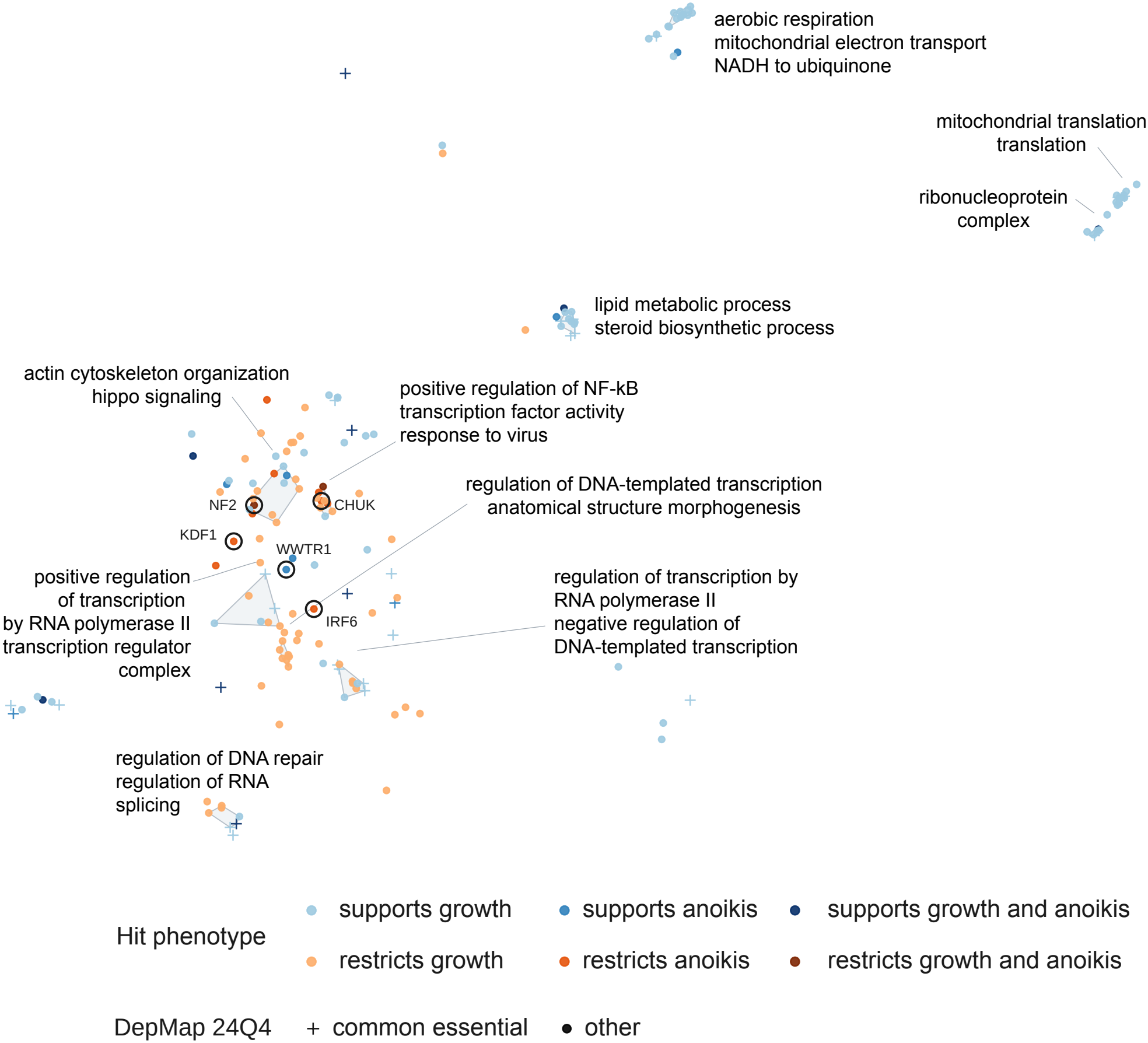
Network integration of screen hits. UMAP of 646 of the 674 screen hits that have an OpenTargets 25.09 record, embedded by protein names, GO biological process terms and the STRING 12.5 physical network, and clustered with Leiden (k = 8 neighbors, constant Potts model, resolution 0.20; 100 clusters). The projection excludes the 67 common-essential clusters (at least half of genes in DepMap 24Q4 common essentials) and is cropped to the remaining genes; the full map is in Figure S4.

Two large clusters of the remaining genes were related to mitochondrial electron transport and mitochondrial translation. In addition to those clusters, further filtering identified three major non-common-essential modules (Table S7). Cluster 12 (n = 13) includes genes related to lipid and sterol biosynthesis, including mevalonate and fatty-acid synthesis enzymes such as *HMGCR*, *HMGCS1*, *FDFT1*, *FDPS*, and *FASN*^51^. Cluster 13 (n = 13) comprises regulators of Hippo signaling and apical polarity (*NF2*, *LATS2*, *WWTR1*, *AMOTL1*, *PALS1*), Rho GTPase and actin-cytoskeleton signaling (*RHOA*, *ROCK2*, *PKN2*, *WASL*), and cell–matrix adhesion and receptor signaling (*ILK*, *EPHB4*), together with *TGFB1* and *RIPK4*. Cluster 20 (n = 11) includes genes related to NF-κB signaling and antiviral responses, such as IKK components (*CHUK*, *IKBKB*, *IKBKG*), *CARD10*, and *EIF2AK2*. Determining which of these modules represent dependencies specific to the HPV16 E6/E7 state is needed in HPV-negative immortalized keratinocytes and HPV-positive carcinoma cells.

## Discussion

### The survival and anoikis-resistance screens returned different kinds of hits

The survival and anoikis-resistance screens returned different kinds of hits. The survival screens mainly identified genes that support growth, most of them essential in many cell types (Figure 1; Table S3), whereas the anoikis-resistance screens mainly recovered genes whose loss increases survival after detachment (Figure 4; Table S6). CRISPRi depletion and CRISPRa enrichment indicate that the targeted genes support growth or survival. In contrast, CRISPRi enrichment and CRISPRa depletion indicate that the targeted genes inhibit growth or survival. The non-common-essential genes that support growth could be candidate host targets if their requirement is shown to depend on E6/E7 and if they can be modulated by a drug without harming normal cells; neither has been tested here. Inhibiting the genes recovered in the anoikis screens would not be a treatment, but they are related to pathways (IKK/NF-κB signaling, the Hippo pathway, keratinocyte differentiation) that normally limit survival of detached cells.

### Reciprocal recovery of the Hippo axis

Loss of *NF2* (merlin) in CRISPRi and activation of *WWTR1* (TAZ) in CRISPRa were recovered in the screens of opposite modality, and both perturbations predict elevated YAP/TAZ activity, supporting the well-established role for Hippo pathway attenuation in anchorage-independent survival^52, 53^. Notably, the Hippo kinase *LATS2* was one of only two genes recovered reciprocally across the CRISPRi and CRISPRa survival screens. These findings align with prior links between HPV E7, PTPN14 degradation, and YAP1 activation^21, 22, 54^. Several caveats apply, however: both *NF2* and *WWTR1* were recovered in late-passage cells, *WWTR1* was a single hit in an underpowered CRISPRa screen whose sufficiency has not yet been independently tested, and *NF2* also scored in the survival screens, meaning a growth-advantage contribution to its anoikis phenotype cannot be excluded.

### IKK/NF-κB and differentiation as a barrier to anoikis resistance

Three IKK subunits (*CHUK*, *IKBKB*, *IKBKG*) and the upstream scaffold *CARD10* were enriched in the freshly transduced CRISPRi anoikis screen, with *CHUK* replicating in the late-passage frozen/recovered cell screen. One interpretation of these data is that IKK signaling in HFK-E6/E7 is coupled to the keratinocyte differentiation program rather than to a classical pro-survival NF-κB output^55–57^. This interpretation is supported by the co-enrichment of *IRF6* and *KDF1* alongside the IKK subunits across both CRISPRi anoikis arms, as both genes are established drivers of keratinocyte differentiation and tumor suppressors in squamous epithelium^48, 58–60^.

### Context-specific dependencies as candidate host-directed targets

Network integration separated common essential from non-common-essential genes, including lipid and sterol biosynthesis (Cluster 12) and mitochondrial pathways. However, many hits, particularly within differentiation and adhesion modules, may reflect general keratinocyte biology rather than E6/E7-specific vulnerabilities. Similarly, our pharmacological comparison of metformin and rotenone illustrates that genetic dependency on a pathway (such as mitochondrial Complex I) does not automatically translate into selective on-target pharmacology. Counter-screens in HPV-negative immortalized N/Tert-1 keratinocytes^26^ and HPV16-positive SiHa carcinoma cells^61^ are needed to establish which dependencies are specific to cells that express HPV16 E6/E7. Candidate genes warrant further validation, including tests of E6/E7 specificity, before being considered as therapeutic targets.

### Limitations

Several features of our experimental model and validation design bear on interpretation. First, HFK-E6/E7 are not transformed cells. While this is a strength for dissecting the early, oncogene-driven events of transformation, before other carcinogenic alterations accumulate, dependencies acquired during malignant progression because of host genetic or epigenetic events are unlikely to be captured. Second, the two donors were analyzed as biological replicates, so donor-specific effects were not assessed; concordance between the donors is reported in the Results. Third, individual growth validations used a single screen-derived sgRNA per gene without HPV-negative or carcinoma comparators, confirming reproducible growth inhibition but not mechanism, off-target exclusion, or E6/E7 specificity. Likewise, metformin was evaluated at millimolar concentrations across non-isogenic cell lines with two to three replicates, and direct Complex I target engagement was not measured. Rotenone was used at low nanomolar doses without a Complex I engagement assay, and the HFK versus HFK-E6/E7 comparison used cells from one donor (HFK-5139).

Additional technical and analytical limitations apply to the screens themselves. CRISPRi can only score genes expressed in keratinocytes, and CRISPRa has limited room to increase genes already highly expressed. Hits in the survival screens were graded, with many sitting near the FDR threshold, and several expected E6/E7-associated genes (such as *TERT*^62^, *UBE3A*^63^, and *ZER1*^64^) were not recovered, likely reflecting incomplete CRISPRi knockdown or suboptimal sgRNA efficiency, meaning negative results provide weak evidence of dispensability. In the anoikis assay, survival in suspension is followed by adherent outgrowth, so enrichment can partly reflect proliferative advantage (as noted for *NF2*). Moreover, the anoikis screens returned very few hits; although internal replication between freshly transduced and frozen/recovered CRISPRi arms is reassuring, the assay’s dynamic range is limited and underpowered for moderate effects, and no conclusions should rest on the negative results of the single-hit CRISPRa anoikis screen. Finally, the DepMap common-essential filter derives from cancer cell lines and may remove genes with distinct essentiality in keratinocytes (while module-level filtering retains some common-essential genes within non-essential clusters), and STRING-based network modules aggregate heterogeneous evidence and should be viewed as functional hypotheses rather than physical complexes.

### Use of AI tools

The study design, experiments, data interpretation, and conclusions are the authors’ work. AI tools were used in preparing the manuscript, as follows. Anthropic’s Claude (Claude Sonnet 5.5 and other Claude 5-series models, accessed through claude.ai and Claude Code) and Google’s Gemini (Gemini 4-series models, accessed via gemini.google.com), together with the Trail Biomed AIEC-for-HPV platform, were used from August to December 2026 to (i) generate a first draft of the manuscript text from processed screen results in the AIEC-for-HPV database, which the authors then revised extensively, rewrote in part, and checked against laboratory records, tables, and figures; (ii) suggest wording for parts of the Abstract, Introduction, Results, and Discussion during revision in response to coauthor comments, which the authors reviewed and edited; (iii) write and run code for data processing, statistics, and figure generation from the source data in Tables S1–S9; (iv) cross-check the text against tables and figures; and (v) edit language, legends, Methods, and formatting. No AI tool was used to generate images, to create or alter data, or to select hits. Every figure, number, and statistical result is generated by code from the source data, which is available with the code at https://github.com/trailbiomed/papini2026-hwanglab-hpv-crispr. All AI-assisted text and code were reviewed, revised, and approved by the authors, who take full responsibility for the content. AI tools are not authors.

## Acknowledgments

We thank the Broad Genetic Perturbation Platform for library production, sequencing and deconvolution; Drs. Skip Virgin and Brian Doehle at the Gates Foundation for their insightful questions and feedback.

## Author contributions

**Danny Papini**: investigation (lead), formal analysis, methodology, writing – original draft preparation; **Leah B Soriaga**: data curation (lead), formal analysis (lead), methodology, software (lead), visualization (equal), writing – original draft preparation; **Chukwudumebi Okonkwo**: investigation, validation, writing – original draft preparation; **Kyoungwha Pang**: investigation, validation, writing – original draft preparation; **Jayoung Choi**: investigation, validation, writing – review & editing; **Kathryn E Woods**: resources, writing – review & editing; **Zeyu Zhu**: investigation, writing – review & editing; **Suji Kim**: investigation, writing – review & editing; **Alina Xiaoyu Yang**: investigation, writing – review & editing; **Karl Munger**: conceptualization, methodology, project administration, resources, supervision, writing – review & editing; **Elizabeth A White**: conceptualization (equal), funding acquisition, methodology, project administration, resources, supervision, writing – review & editing; **Amalio Telenti**: project administration, software, supervision, writing – original draft preparation; **Seungmin Hwang**: conceptualization (equal), data curation, formal analysis, funding acquisition (lead), investigation, methodology, project administration, supervision, visualization (equal), writing – original draft preparation (lead).

## Materials and Methods

### Cell culture

Neonatal human foreskin keratinocytes (HFKs) from two deidentified donors (designated HFK-5137 and HFK-5139) were obtained from the University of Pennsylvania Skin Biology and Diseases Resource-Based Center (SBDRC) and grown in keratinocyte serum-free medium (K-SFM) modified as previously described^65^. Briefly, K-SFM (Thermo Fisher Scientific, 17005042) was supplemented with 25 ug/mL bovine pituitary extract (BPE), 0.2 ng/mL Epidermal Growth Factor (Sigma-Aldrich, E9644), 0.3 mM CaCl_2_ (final concentration ∼0.4 mM) and 1% penicillin–streptomycin (Thermo Fisher Scientific, 15140122). Cells were cultured in in 10-cm dishes (Corning, 353003) and 15-cm dishes (VistaLab Technologies, 229651). Cells were dissociated with TrypLE Express Enzyme (Thermo Fisher Scientific, 12604039) for 8 min at 37 °C, pelleted at 300 × g for 5 min, and resuspended and reseeded in K-SFM. Cultures were kept subconfluent and passaged every 3 days. SiHa (ATCC, HTB-35), Ca Ski (ATCC, CRM-CRL-1550), and MS751 (ATCC, HTB-34) were purchased from ATCC and cultured in DMEM (Corning, 10-013-CV) with 10% FBS (Fetal Bovine Serum, Sigma-Aldrich, F2442) and 1% penicillin–streptomycin.

### CRISPR screening cell line generation

Primary HFK-5137 and HFK-5139 cells were simultaneously transduced with the retroviral vector pLXSN16E6E7 (a gift from Denise Galloway [Addgene plasmid # 52394; http://n2t.net/addgene:52394; RRID:Addgene_52394]) and with one lentiviral vector encoding either dCas9-KRAB (pRDA_178, for CRISPRi), dCas9-VP64 (pRDA_177, for CRISPRa), or Cas9 (pXPR_217, for CRISPRko). Cell populations were selected with 150 µg/mL G418 and 20 µg/mL hygromycin. Frozen vials of 2x10^5^ cells were used to start each screen. Unless stated otherwise, all cells in this study express HPV16 E6/E7 together with a dCas9 effector (HFK-E6/E7; donors HFK-5137 and HFK-5139). The only cells without E6/E7 are the parental HFK-5139 cells in Figure 3.

### Lentivirus production

Lentivirus was produced following the Broad Institute Genetic Perturbation Platform (GPP) protocol for production in flasks. psPAX2 (a gift from Didier Trono [Addgene plasmid # 12260; http://n2t.net/addgene:12260; RRID:Addgene_12260]) and pMD2.G (a gift from Didier Trono [Addgene plasmid # 12259; http://n2t.net/addgene:12259; RRID:Addgene_12259]) were obtained from the GPP and used as the packaging and envelope plasmids. The Dolcetto Set A (GPP catalog no. CP0055; CRISPRi) and Calabrese Set A (GPP catalog no. CP0052; CRISPRa) libraries^29^ were purchased from the GPP and used as transfer plasmids. Virus was harvested, filtered (0.45 µm), aliquoted and stored at −80 °C. For individual confirmation, one sgRNA per gene was chosen from the screen’s guide-level counts for the earliest and strongest depletion (Table S8). Annealed oligos with BsmBI overhangs were cloned into pXPR_050 (CRISPRi) or pXPR_502 (CRISPRa), and inserts were confirmed by Sanger sequencing (Genewiz). Plasmids were prepared with the ZymoPURE Plasmid Miniprep Kit (Zymo Research, D4210). Virus for each target gene was produced in one 10-cm dish of 293T cells (about 18 mL filtered harvest) by transfecting 10 µg transfer plasmid, 3.5 µg pMD2.G and 6.5 µg psPAX2 with 60 µL TransIT-LT1 (Mirus Bio, MIR 2300) in DMEM/10% FBS/1% penicillin–streptomycin. MOI was estimated by relative survival of the transduced cells under drug selection compared to untreated condition. Optimal MOI of transduction was set solely through direct viral titration and volume scaling without any chemical enhancers.

### Survival screens

Cells carrying HPV16 E6/E7 and either dCas9-KRAB or dCas9-VP64 were thawed from 2x10^5^-cell vials and expanded for 19 days before transduction. They were transduced with Dolcetto A or Calabrese A at an estimated MOI of 0.17–0.50, giving estimated coverage of 388-758x per sgRNA (Table S1). Two days after transduction, cells were selected in 0.5 µg/mL puromycin and passaged every 3 days for 39 days after the selection. gDNA was extracted from sampled passages with the DNeasy Blood & Tissue Kit (Qiagen, 69504) and sequenced at the GPP. The final passage was frozen in K-SFM with 10% DMSO.

### Anoikis-resistance screens

The fresh-cell CRISPRi screen used cells transduced at 421x (HFK-5137, MOI 0.47) or 368x (HFK-5139, MOI 0.35), passaged for 5 days after the start of puromycin selection, then placed in suspension at 1560x or 1195x coverage (D26 sample = input). The frozen-cell screens used D60 cells expanded to 1677-1739x coverage, with cells at 500x kept as input. Cells were seeded at 3.3x10^5^ cells/mL in 100-mm ultra-low attachment dishes (Corning, 4615) for 48 hours and then recovered. Clumps were dissociated with 1 mL 0.25% trypsin-EDTA (Thermo Fisher Scientific, 25200114) per 3.3x10^6^ cells for 5 min at 37 °C and neutralized with DMEM/10% FBS/1% penicillin–streptomycin. Cells were pelleted at 300 x g for 5 min, resuspended in K-SFM and seeded at 3.3x10^6^ cells per 15-cm dish. Cells recovered for 15 days (fresh) or 12 days (frozen) until counts matched input. Samples were then taken for gDNA as above. Time points were: fresh CRISPRi D26 vs D43; frozen CRISPRi D70/74 vs D84/88; frozen CRISPRa D70 vs D84.

### Sequencing and count generation

gDNA was amplified with ARGON (5’-TTGTGGAAAGGACGAAACACCG-3’) and KERMIT (5’-TCTACTATTCTTTCCCCTGCACTGT-3’) primers, sequenced at the GPP, and deconvolved to guide-level counts as described^66^. Reads per guide are described in Table S2.

### Statistical analysis of screens

For the time-course survival screens, genes were scored using MAGeCK MLE (v0.5.9.5)^30^ and modelled using a design matrix with a baseline term (Day 24), a donor term and one coefficient per time point (Day 27 to 60). Genes were called a hit at a time point when its permutation FDR was below 0.05; its selection direction is the sign of that time point’s fit coefficient/beta (positive, guide enrichment; negative, guide depletion). For each screen and selection direction, genes were prioritized based on aggregate ranking. Hit count (more is better), best FDR (lower is better) and best beta (larger absolute value is better) are each ranked with ties averaged and scaled as 100 × (1 − (r − 1)/(n − 1)), where r is the rank and n the number of gene hits in that selection (100 when n = 1); the aggregate rank is the mean of the three. For the anoikis-resistance screens, genes were scored for guide depletion or enrichment between the early versus the late time point using MAGeCK RRA (v0.5.9.5)^67^ and called a hit based on FDR < 0.05. Total count normalization was used to account for the library size differences prior to RRA scoring.

### Hit identity and annotation

Screen symbols were resolved to HGNC IDs against the HGNC 2026-08-07 complete set^68^: an approved symbol first, then a previous symbol belonging to exactly one approved record, then an alias belonging to exactly one; a symbol shared by several records resolves to none. Sources were joined on HGNC, Ensembl or Entrez IDs, never on symbols. Common essentials are the DepMap Public 24Q4 CRISPR-inferred common essentials [https://depmap.org/portal/].

### Network construction and module detection

*Gene representation*. Of 674 gene hits, the 646 with an OpenTargets 25.09 record^69^ were represented by three fields: protein names, GO biological process terms^49^ from OpenTargets annotation, and the STRING physical network (v12.5). Protein names and individual GO terms were embedded as unit vectors with sentence-transformers/all-mpnet-base-v2 (revision e8c3b32edf54; sentence-transformers 6.2.0)^70, 71^. A gene’s GO vector is the mean of its term vectors weighted by log(N / max(n, 2)), where n is the number of the N embedded genes annotated with term t. If all weights are zero, the unweighted mean is used. For the network field, a random walk with restart (restart probability 0.5) was run from each gene on the genome-wide STRING 12.5 physical network^50^. Edges with combined score ≥ 400 were kept and weighted by the STRING score/1000, and the walk ran until the maximum change fell below 10^-10^ or for at most 200 iterations. Each profile p over the network’s m proteins was transformed as log(p + 1/m) − log(1/m), following Mashup^72^ without the dimension reduction step. Each field vector was scaled to unit length. The fields were then concatenated, with missing fields set to zero, and the result was renormalized. The cosine similarity of genes a and b was computed as the sum of their shared-field cosines divided by √(f_a·f_b), where f is a gene’s number of non-missing fields. A missing field thus lowers similarity rather than being ignored. *Clustering*. Each gene was linked to its 8 most similar genes (k-nearest neighbors), and the resulting graph was clustered with Leiden^73^ in igraph [https://igraph.org/]. Leiden used the constant Potts model at resolution 0.20 and seed 0, run to convergence, and clusters were numbered by size. The neighbor count and resolution came from a sweep over k neighbor counts of 5, 8, 10, and 15 and resolutions 0.05–0.60 (step 0.05), with 10 seeds per setting. Stability was the mean adjusted Rand index between the first seed’s partition and each of the other nine. We selected the largest resolution with stability ≥ 0.9 and median cluster size ≥ 3. This gave 100 clusters, of which 67 were common essential, meaning at least half of their genes were common essential. Each cluster was annotated per field with the three GO terms having the smallest hypergeometric upper-tail probability for cluster interpretation, using the embedded genes as background. *Visualization*. Concatenated gene representation vectors were projected with UMAP^74^ (cosine metric, 15 neighbours, minimum distance 0.1, seed 42). The 34 clusters with ≥ 8 genes are labelled by their top biological process term, or by their top two terms in figures that exclude common-essential clusters.

### Growth confirmation of survival-screen hits

For each virus, 1x10^6^ HFK-E6/E7 cells were seeded in a 15-cm dish and transduced the next day. Two days after transduction, cells were passaged into 0.5 µg/mL puromycin. Three days later (first passage after selection, time point 1), cells were moved to a 10-cm dish and the remainder lysed in TRIzol LS (ThermoFisher Scientific, 10296028). Cells were counted with disposable hemocytometers (Thomas Scientific LLC, 1190H07) and passaged every 3 days, and cumulative population doublings were calculated at each passage. When a culture fell to 1x10^5^ cells or fewer, all cells were lysed in TRIzol LS (time point 2). A non-targeting intergenic control (IGC) sgRNA was run in parallel. Each gene was tested in both donor lines in two independent experiments.

### RNA extraction and RT-qPCR

RNA was extracted with the Direct-zol RNA Miniprep kit (Zymo Research, R2052), reverse-transcribed with iScript Reverse Transcription Supermix (Bio-Rad, 1708841), and amplified with SsoAdvanced Universal SYBR Green Supermix (Bio-Rad, 1725272) on a CFX Opus 96 system, annealing at 58 °C. Targets and HPV16 E7 were normalized to *GAPDH* or *ACTB* and expressed as log₂ fold change relative to IGC (Table S9).

### Pharmacologic testing

HFK-5139, HFK-5139 expressing HPV16 E6/E7 and dCas9-KRAB (pLXSN16E6E7 + pRDA_178), and the HPV-positive cervical cancer lines SiHa, Ca Ski and MS751 were treated with vehicle (PBS for metformin, DMSO for rotenone), metformin (MedChemExpress, HY-B0627; 1 or 2 mM) or rotenone (MedChemExpress, HY-B1756; 2 or 6 nM). Doses came from range-finding crystal-violet and MTS assays (metformin 0.1 µM–2 mM; rotenone 1 nM–10 µM) in HFK-5139, HFK-E6/E7 and N/Tert-1 cells. For the growth curves, cells were counted every 3 days and replated at the same density, with drug replaced at each passage, and cumulative population doublings were calculated. Relative growth is treated doublings divided by vehicle doublings from the matched replicate.

### Growth confirmation statistics

Population doublings at each passage were calculated as log_2_(cells counted ÷ cells seeded) and summed to give cumulative population doublings (CPD). Growth rate (doublings per day) was the slope of a linear fit of CPD against days after selection through each culture’s last measured day, and effect size was the difference from the matched IGC culture in the same run. Depletion was tested with γ = [CPD(gene) − CPD(IGC)] ÷ CPD(IGC) on each culture’s last measured day, using a one-sided one-sample t test of γ < 0 across four runs per gene (two donors × two experiments); the direction was fixed by the screen. Benjamini–Hochberg correction was applied within the 12 CRISPRi and within the 14 CRISPRa hits. For RT-qPCR, log_2_ fold change versus IGC (normalized to *GAPDH* or *ACTB*) was tested against 0 by a two-sided one-sample t test (n = 4 runs per gene), with Benjamini–Hochberg correction within each panel and time point. Screen rank was related to effect size by Spearman’s ρ with two-sided permutation P values; the growth-rate difference was the primary measure, and γ and ΔCPD were sensitivity analyses (Table S5). For the pharmacology experiments, relative growth (treated ÷ vehicle doublings from the matched replicate) was compared across cell types by paired and Welch t tests, as in Figure 3; P values are unadjusted and n is two or three per cell type.

### Data and code availability

Supporting code to generate figures and analyses for manuscript are available at https://github.com/trailbiomed/papini2026-hwanglab-hpv-crispr. Raw guide counts and gene-level results for all five screens are deposited in BioGRID; https://wiki.thebiogrid.org/doku.php/orcs:prepublication_datasets:papini2026.

Supplementary Tables S2, S3, S6, and S7 provide hit calls, annotations and network results.

---

**Figure S1.**
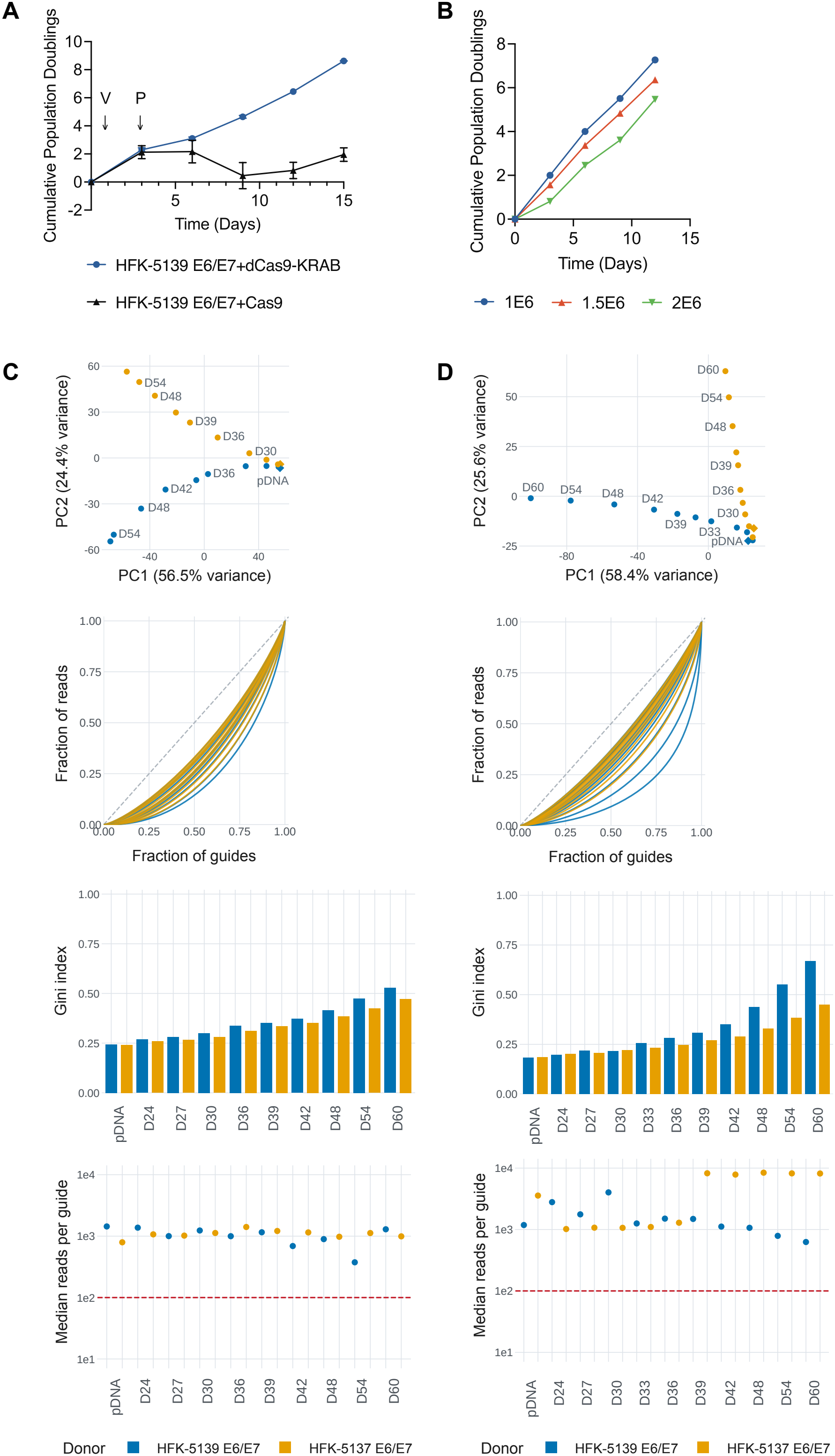
Survival screen optimization and quality control. (A) Cumulative population doublings of HFK-5139 E6/E7 cells with dCas9-KRAB or Cas9 after transduction with a genome-wide CRISPRko library (Jacquere, GPP catalog no. CP0081). V, transduction; P, puromycin selection. (B) Cumulative population doublings of HFK-5139 E6/E7 cells with dCas9-KRAB seeded at the densities shown in 15-cm dishes. (C, D) QC of the CRISPRi (C; Dolcetto Set A, GPP catalog no. CP0055) and CRISPRa (D; Calabrese Set A, GPP catalog no.CP0052) survival screens. From top to bottom: counts PCA (PC1 vs PC2 of log10 median-normalized guide counts), Lorenz curves, Gini index of guide inequality, and median reads per guide for every sample (dashed line, 100 reads per guide). Color shows donor; in the PCA, marker shape separates plasmid library from selection time points.

**Figure S2.**
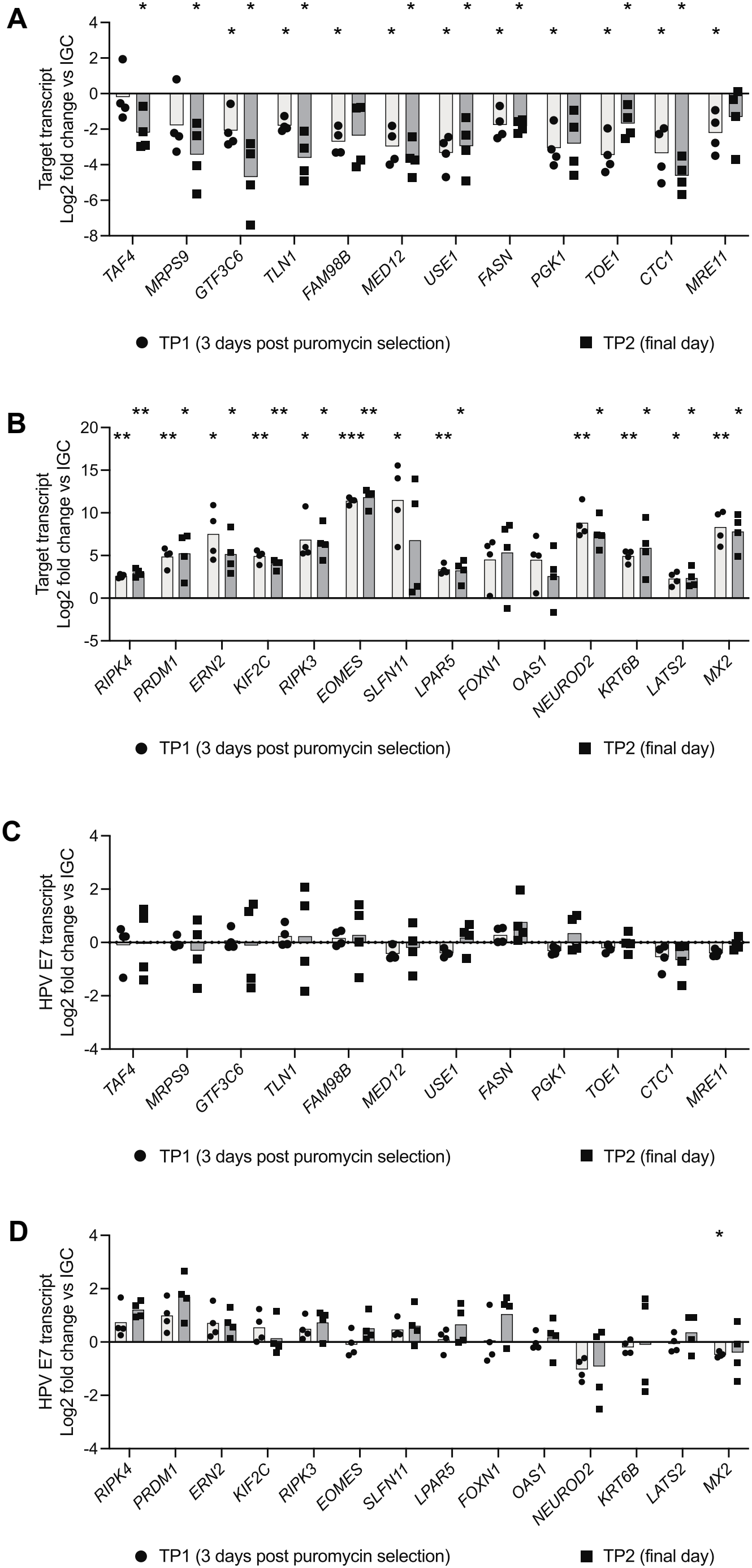
Target and E7 transcript levels after individual perturbation. RT-qPCR of (A) CRISPRi targets, (B) CRISPRa targets, (C) HPV16 E7 in the CRISPRi target cells, and (D) HPV16 E7 in the CRISPRa target cells. Values are log₂ fold change against IGC after normalization to *GAPDH* or *ACTB*, at 3 days after puromycin selection (time point 1 [TP1], circles) and on the final day of culture (time point 2 [TP2], squares). Bars show the mean; points are individual runs (n = 4 runs per gene). One-sample t test of log_2_ fold change against 0, with Benjamini–Hochberg correction within each panel and time point. *, q < 0.05; **, q < 0.01; ***, q < 0.001.

**Figure S3.**
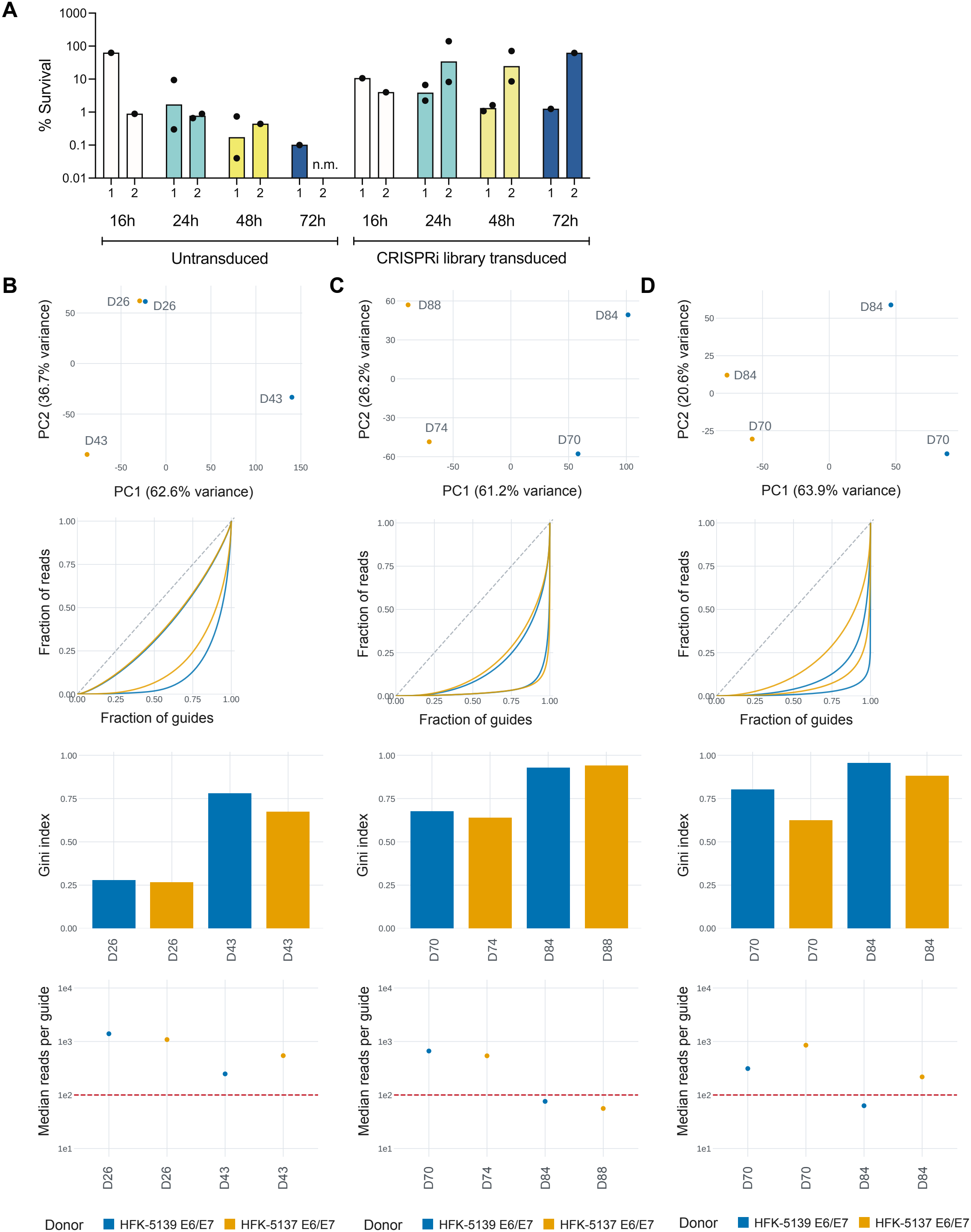
Anoikis resistance screen optimization and quality control. (A) Survival at 6 days, relative to seeding number, of untransduced HFK-E6/E7 cells expressing dCas9-KRAB (left) and the cells transduced with the genome-wide CRISPRi library (right), after a first incubation on ultra-low attachment (ULA) dishes for 16, 24, 48 or 72 h (1) and a second 48-h incubation (2). n.m.: not measured. (B-D) QC of the anoikis-resistance screens: (B) CRISPRi, fresh cells (Dolcetto Set A); (C) CRISPRi, frozen/recovered cells (Dolcetto Set A); (D) CRISPRa, frozen/recovered cells (Calabrese Set A). Panels show, top to bottom, counts PCA, Lorenz curves, Gini index and median reads per guide (dashed line, 100 reads per guide). Color shows donor.

**Figure S4.**
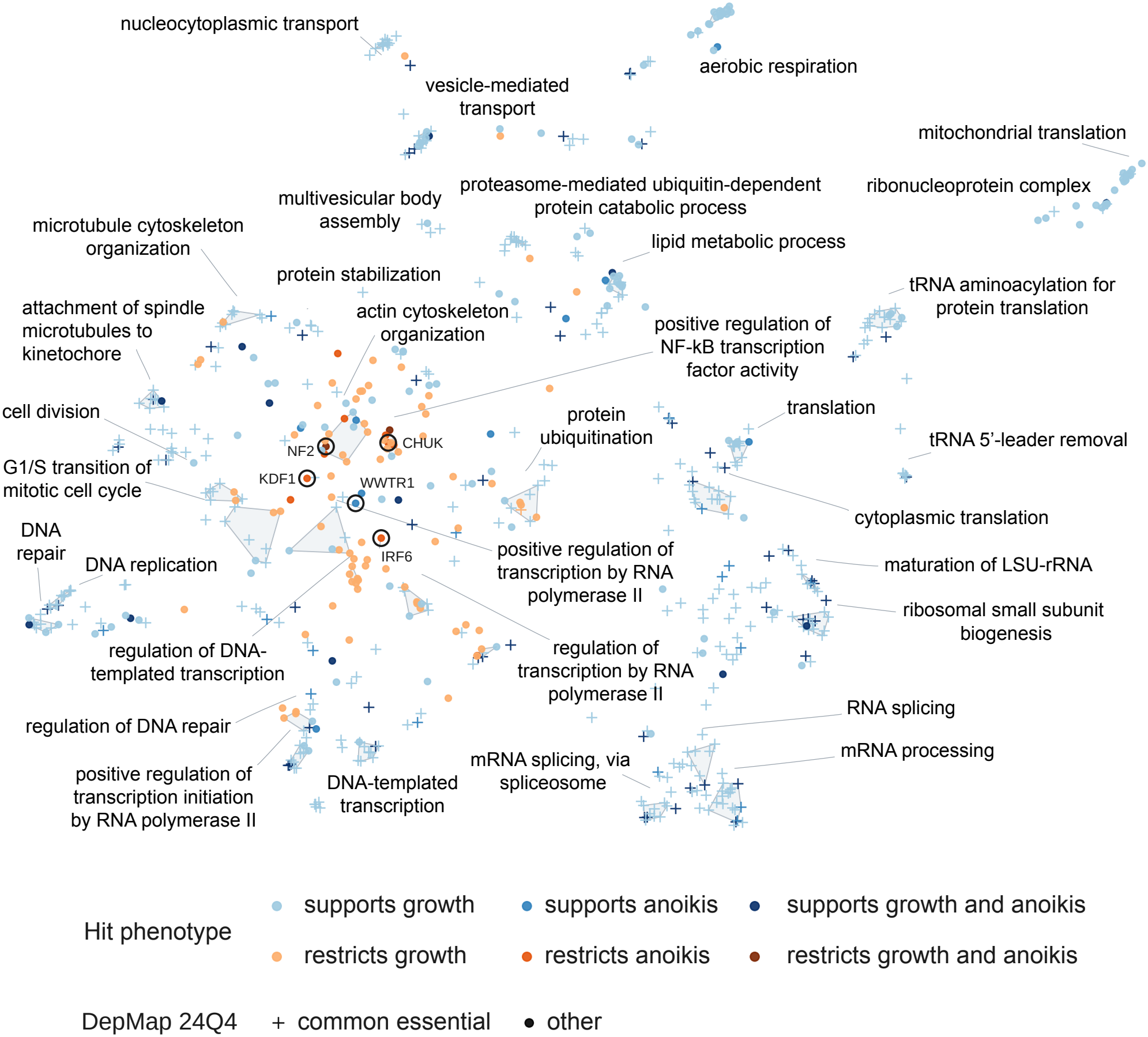
Network integration of screen hits. UMAP of 646 of the 674 screen hits that have an OpenTargets 25.09 record (including common essentials), embedded by protein names, GO biological process terms and the STRING 12.5 physical network, and clustered with Leiden (k = 8 neighbors, constant Potts model, resolution 0.20; 100 clusters). Blue, genes supporting a phenotype; orange, genes restricting it; darker where a gene is a hit for both growth and anoikis. Rings mark hits in a frozen-cell anoikis screen (CRISPRi or CRISPRa). Clusters of 8 or more genes are labelled with their most over-represented GO biological process term.

## Tables

**Table S1. Overview of the CRISPR screens.** Key parameters of each screen: modality, library, donors, time points, cell number and coverage at transduction (estimated MOI), selection and sampling days. Donor column refers to HFK-E6/E7 cells (HFK-5137 and HFK-5139).

**Table S2. Per-sample QC metrics.** For every sample in every screen: total reads, median and maximum reads per guide, percent of guides with zero reads, and guide inequality (Gini index).

**Table S3. Survival-screen hits.** Union of hits from the CRISPRi and CRISPRa time-course screens (MAGeCK MLE; FDR < 0.05 at any time point). For each gene: direction, hit count, best FDR, best beta, aggregate rank (0–100, higher is better) and DepMap 24Q4 common-essential status.

**Table S4. Hits chosen for individual confirmation.** The 12 CRISPRi and 14 CRISPRa growth-inhibiting hits, with screen, confirmation order, aggregate screen score (0–100, higher is better), position among the non-common-essential growth-inhibiting hits (of 144 CRISPRi, 50 CRISPRa), IDG target development level and gene name.

**Table S5. Statistics for individual confirmation.** (A) For each of the 26 hits, γ = [CPD(gene) − CPD(IGC)] ÷ CPD(IGC) on each culture’s last measured day in four runs (HFK-5137 and HFK-5139, two experiments each), with a one-sided one-sample t test of γ < 0 and Benjamini–Hochberg correction within the 12 CRISPRi and the 14 CRISPRa hits; mean endpoint ΔCPD and the last measured day of each run; and growth rate (doublings/day; slope of a linear fit of CPD against days after selection) with the difference from the matched IGC, a paired t test across runs, and BH correction within modality. (B) Spearman correlation between screen rank, best beta or hit count and each validation measure, with two-sided permutation P values. The growth-rate difference against aggregate rank is the primary analysis; the other combinations are sensitivity analyses and should not be read as confirmatory. Donor numbers refer to HFK-E6/E7 cells (HFK-5137 and HFK-5139).

**Table S6. Anoikis-resistance screen hits.** Union of hits from all three screens. For each screen and direction: MAGeCK RRA FDR, log fold change, rank and hit call. An empty cell means the gene was not scored in that screen. Screen codes: “CRISPRi anoikis-resistance fresh”, freshly transduced cells; “CRISPRi anoikis-resistance frozen” and “CRISPRa anoikis-resistance frozen”, D60 frozen/recovered cells.

**Table S7. Hit network.** All 674 hit genes; 646 have an OpenTargets 25.09 record and are embedded in the network. For these, cluster_bp_string is the Leiden cluster and ce_cluster_bp_string marks common-essential clusters.

**Table S8. sgRNAs for individual confirmation.** One sgRNA per gene, chosen from the screen’s guide-level counts for the earliest and strongest depletion, and the intergenic control.

**Table S9. RT-qPCR primers.** Forward and reverse primers for the 26 targets, HPV16 E7 and the reference genes (*GAPDH*, *ACTB*). All used an annealing temperature of 58 °C

